# Intertrophic and intratrophic timescales of community variability

**DOI:** 10.64898/2026.12.22.776117

**Authors:** Gregory L. Britten

## Abstract

Ecosystem dynamics are mediated by trophically structured ecological communities. Communities within trophic levels (intratrophic) interact and compete for resources, whereas communities across trophic levels (intertrophic) exchange mass and cycle resources. However, many ecosystem models ignore intratrophic dynamics and focus on intertrophic processes described by aggregated bulk nutrient and biomass fluxes. Here we explicitly separate intratrophic and intertrophic timescales to study how intratrophic interactions impact emergent ecosystem dynamics. We leverage random community matrices and stochastic autoregressive models to study how trophically structured communities respond to stochastic perturbations. Using random matrix ensembles, we show how ecosystem dynamics depend on a balance of intratrophic and intertrophic timescales and how intratrophic timescales create non-Markovian ecosystem memory. We further show how food web structure, the number of trophic levels, and consumer generalism alter the balance of intratrophic and intertrophic timescales. These results have implications for modeling ecosystem dynamics, suggesting that intratrophic dynamics are critical for accurately predicting the timescale of ecosystem responses to perturbation.

**Central Question:** How do interactions within trophic levels (intratrophic) impact the timescales of mass and energy exchange across trophic levels (intertrophic)?

**Answer:** Using random community matrices and stochastic autoregressive models, we show that intratrophic interactions create non-Markovian memory in aggregated ecosystem dynamics that cannot be recovered from bulk intertrophic dynamics alone. Intratrophic interactions redden the ecosystem dynamics spectrum and slow the decay of perturbations. Trophic complexity and consumer generalism further increase the ecosystem memory. Resolving intratrophic dynamics is therefore needed to accurately predict how ecosystems respond to perturbation.

## 1 Introduction

Ecosystem models are widely used to characterize biomass and nutrient cycling in the environment. From early biomass representations to functional group models now embedded in coupled Earth system models (Sitch et al. 2003; Fisher et al. 2018; Séférian et al. 2020), ecosystem models are increasingly used to predict the response of ecosystem processes to environmental change. A central application, for example, is predicting the ecosystem impacts of climate change, where ensembles of earth system models project changes in ecosystem productivity (Bopp et al. 2013; Kwiatkowski et al. 2020), carbon dynamics (Friedlingstein et al. 2006; Arora et al. 2020), and natural resources (Lotze et al. 2019; Rosenzweig et al. 2014). In these models, bulk trophic groups are typically aggregated as one or a small number of state variables, with each representing a diverse pool of species with similar trophic positions.

While convenient, trophic aggregation ignores the community dynamics present within trophic levels (intratrophic) which can include complex interactions such as mutualism, commensalism, shared predation, and higher-order interactions (Lima-Mendez et al. 2015). Intratrophic interactions among species can generate a wide range of dynamics, from competitive exclusion to stable or fluctuating coexistence and continual turnover in relative abundance (Huisman and Weissing 1999; Chesson 2000). Exclusion is governed by timescales set by fitness differences, which can be long relative to environmental forcing, so that many communities sit far from competitive equilibrium (Hutchinson 1961). Community assembly and turnover therefore generate dynamics internal to a trophic level that can be invisible in its aggregate biomass.

Despite known dynamics of intratrophic community ecology, intratrophic interactions are rarely considered in large scale ecosystem models. One reason is computational, since every added taxa or group adds an additional state variable that must be solved for on a potentially high dimensional spatial grid. Interactions among state variables become higher dimensional still, with up to *J*^2^ pairwise first-order interactions for a community of *J* species. Aggregation is therefore necessary; however, the dynamical consequences of aggregation are poorly acknowledged in the ecosystem modeling literature (but see Gardner et al. 1982; Iwasa et al. 1987; Fulton et al. 2003). Here we leverage random matrix theory (May 1972) and autoregressive models (Ives et al. 2003) to explicitly separate intratrophic and intertrophic timescales of community variability to understand how intratrophic interactions can impact ecosystem dynamics. We generate random matrix ensembles where the community matrix is structured into intratrophic and intertrophic components. We systematically vary the timescales (eigenvalues) associated with intratrophic and intertrophic interactions. We analyze how changes in the balance of intratrophic and intertrophic timescales impact the emergent ecosystem dynamics in terms of the community’s response to perturbation. Finally, we vary the food web configuration of the community by adding specialist and generalist higher predators to study how intertrophic complexity modulates the role of intratrophic interactions.

## 2 Methods

### 2.1 Vector autoregressive communities

Consider *J* species, with abundance or biomass represented by the vector **x**(*t*) ∈ ℝ^*J*^, modeled as a first-order vector autoregression (VAR(1))

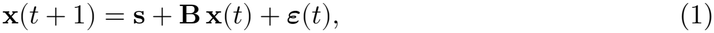

where **s** is a constant vector of external inputs, **B** is the community matrix encoding community interactions, and ***ε*** is the stochastic perturbation described by

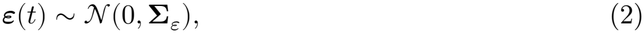

where the stochastic perturbations have a mean of zero and covariance **Σ**_ε_, taken here as **Σ**_ε_ = *σ*^2^**I**, where *σ*^2^ is variance of individual shocks, and **I** is the *J* × *J* identity matrix. This model has been widely used in the study of community ecology; for example, May (1972) used the deterministic, continuous-time analog to demonstrate classic relationships between complexity and stability. Ives et al. (2003) framed the community matrix in a discrete-time, stochastic formulation in Equation 1 which can be used to study system response to stochastic perturbation and can readily be fit to time series data for empirical analyses. The two representations are related through **B** ≈ **I** + **A**Δ*t* for a continuous-time community matrix **A**.

The community dynamics of Equation 1 is characterized by a range of timescales associated with the eigenvalues and eigenmodes of **B**. This eigenvalue view of stability and return time is well characterized for stochastic community models (Ives et al. 2003). The community is stationary if and only if the spectral radius of **B** satisfies

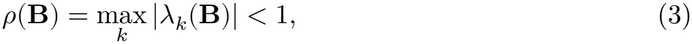

where *ρ*(**B**) is the spectral radius and *λ*_*k*_(**B**) is the *k*th eigenvalue of **B**. This condition says that perturbations to the eigenmodes of the community decay with time. Following Ives et al. (2003), the timescale associated with the *k*th eigenmode is found by solving for the timescale *τ*_*k*_

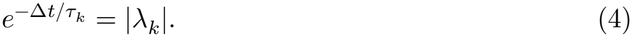

Eigenvalues of **B** can be complex, in which case they occur in conjugate pairs and the corresponding eigenmode oscillates as it decays. The period of oscillation is set by the argument of *λ*_*k*_,

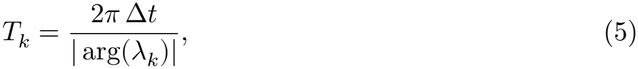

so that an eigenvalue near the positive real axis decays without oscillating, one near the negative real axis alternates sign every time step, and one near the imaginary axis cycles with a non-zero period. The full set of eigenvalues, or eigenvalue spectrum, therefore describes both how quickly and in what way perturbations to the community decay.

The stationary mean of the community process is then found by solving Equation 1 which gives the stationary mean vector

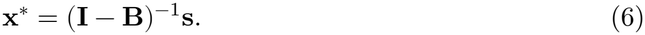

The variance of the stationary community, Σ_*x*_ = Cov(x(*t*)), is found by solving the Lyapunov equation

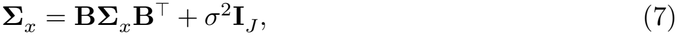

giving the following formula via vectorization and the Kronecker product ⊗,

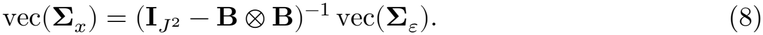

Following Hamilton (1994), the spectral density for the stationary system is given as

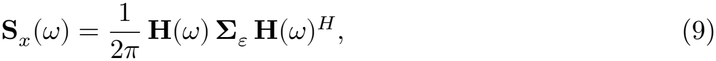

where **H**(*ω*) is the transfer function defined as

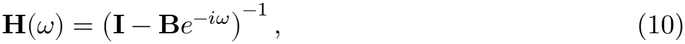

and **H**(*ω*)^*H*^ is

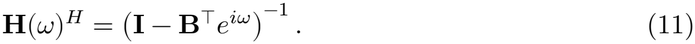

### 2.2 Trophic structure

We now assume **x**(*t*) contains *J*_*N*_, *J*_*P*_, *J*_*H*_, *J*_*D*_ individual state variables belonging to four trophic groups: nutrients (N), primary producers (P), heterotrophs (H), and detritus (D), with *J* = *J*_*N*_ + *J*_*P*_ + *J*_*H*_ + *J*_*D*_. Cycling between these groups represents the aggregate ecosystem dynamics, as described below.

We assume the resource pool N receives the only external source to the community, constituting the only non-zero entries of **s**, so that P, H, D receive no external inputs and are maintained purely through trophic coupling to N supply. With this trophic structure, **B** is partitioned into 4 × 4 blocks with consistent sign constraints, following the sign template

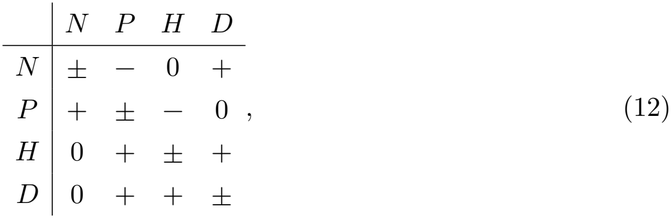

encoding the intertrophic dynamics where P consumes N; D remineralizes to N; N grows P; H consumes P; P and D feed H; P and H die to become D. Because paired blocks are constructed independently (see below), **B** is interpreted as a linearization that includes biomass transfer efficiencies and other losses and is not a mass-conserving flux matrix. The sign structure implies the following block structure to **B**

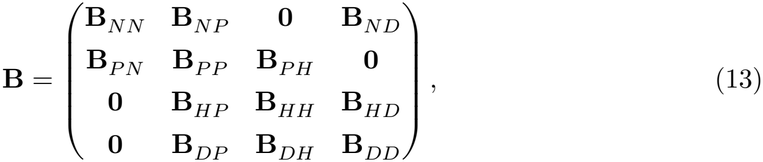

where block matrices are zeroed out where there is no intertrophic interaction between the groups, while elements of **B**_*NP*_ and **B**_*PH*_ are constrained to be negative and all other non-zero off-diagonal blocks are constrained to be positive, while the within-group (diagonal) blocks are left unconstrained in sign and represent a diversity of positive and negative intratrophic interactions.

### 2.3 Ecosystem dynamics

The aggregate ecosystem state 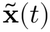 is simply the instantaneous group sums of the community state,

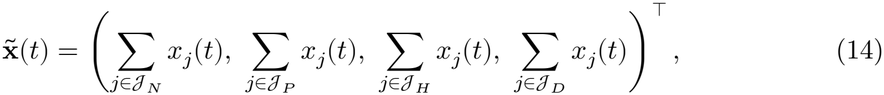

where 𝒥_*X*_ is the set of the *J*_*X*_ species in group *X*, written compactly via a linear coarse-graining matrix **C**

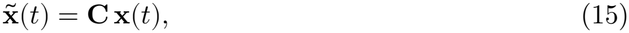

where elements of **C** are either 0 or 1 and serve to sum the elements of **x**(*t*). Each column of **C** has one non-zero entry with the row of the non-zero entry determining to which group the element of x(*t*) is aggregated.

We now have a fine-grained community process **x**(*t*) and its coarse-grained ecosystem dynamics 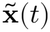. The ecosystem process is stationary if the community process is stationary via the linearity of Equation 15. As 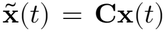 is a linear transformation of **x**(*t*), its stationary mean is obtained directly as

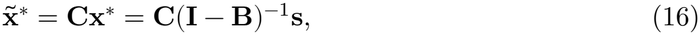

and its variance as

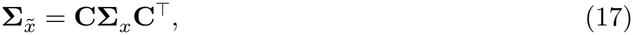

where **x**^*^ and **Σ**_*x*_ are the fine-grained mean and covariance defined above.

Importantly, the coarse-grained 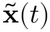 process is not a first-order Markov process. Following Lütkepohl (2005), the coarse-grained VAR is a vector autoregressive moving average (VARMA) process with vector autoregressive order at most *J* and moving average order at most *J* − 1. In general, the VARMA process can be represented as a lagged impulse response

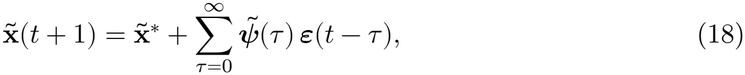

where

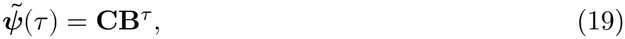

which is the *K* × *J* response kernel, with *K* the number of trophic groups (*K* = 4 for the NPHD web), that maps species-level shocks to the aggregate variables, and the autocovariance of the aggregate is

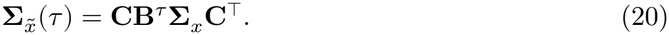

The function 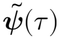 governs the timescale over which perturbations to the aggregated ecosystem decay with time. Because the kernel acts on species-level shocks ***ε***(*t* − *τ*), the aggregate cannot in general be written in terms of aggregated shocks **C*ε*** alone, and this is the source of its non-Markovian memory.

The coarse-grained spectral density also follows from the linear aggregation

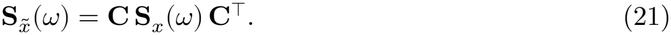

### 2.4 Random matrix analysis

We compare trophically structured VAR dynamics to unstructured VAR dynamics via random matrix simulations. This allows us to statistically study the properties of trophic matrix ensembles while sampling over a wide range of potential community configurations. The starting point of our trophic random matrix generator is the unstructured standard Gaussian random matrix **B** with entries drawn as

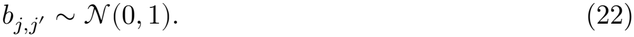

For structured communities, we adopt a simple rejection sampling approach where we first sample from Equation 22, then zero-out blocks according to the sign template in Equation 13. For signed blocks, we take the absolute value of all non-zero off-diagonal blocks and multiply by −1 if the block is signed negative, thereby satisfying the structure of the trophic dynamics.

We separate intratrophic timescales defined by diagonal blocks from intertrophic ecosystem timescales. Block eigenvalues are constrained to a target spectral radius. After generating trophic matrices, we rescale the coefficient of each within-group block **B**_*XX*_ to have a target spectral radius *ρ*_*w*_. Because *ρ*(*c***A**) = |*c*|*ρ*(**A**) for any scalar *c* (Horn and Johnson 2013), the scaling is

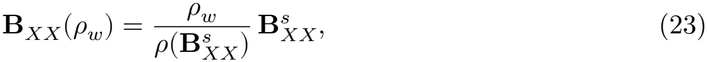

where 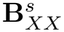 is the initially sampled matrix and 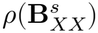 is its spectral radius. The scaling for between-group blocks **B**_*XY*_ must account for non-square matrices where there can be different numbers of species at different trophic levels, in which case we scale by the spectral norm rather than the spectral radius. Because *σ*_max_(*c***A**) = |*c*|*σ*_max_(**A**) (Horn and Johnson 2013), each rescaled block then has spectral norm *ρ*_*b*_ according to

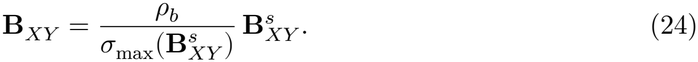

The overall spectral radius *ρ*(**B**) depends nonlinearly on both *ρ*_*w*_ and *ρ*_*b*_. We compute *ρ*(**B**) for every sampled combination of *ρ*_*w*_ and *ρ*_*b*_. Draws with *ρ*(**B**) ≥ 1 violate the stationarity condition in Equation 3 and are rejected, so all ensemble statistics are conditioned on stationary communities. We record the fraction of accepted draws for each combination of *ρ*_*w*_ and *ρ*_*b*_. We also record the eigenvalue spectrum of **B**, which we pool across draws and plot in the complex plane. Under the circular law, the eigenvalues of an unstructured Gaussian random matrix fill a disk centered on the origin (Tao and Vu 2010; Allesina and Tang 2012), so departures from a disk, such as isolated outlying eigenvalues, identify eigenmodes created by trophic structure (Neutel et al. 2002; Allesina et al. 2015). We also compute how the response ‖**Ψ**(*j*)‖ decays with lag *j* via the slope of log‖**Ψ**(*j*)‖ with lag

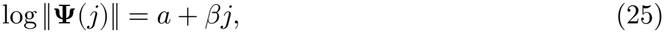

where **Ψ**(*j*) is the response kernel as defined in Equations 18 and 19, *a* is the intercept and *β* is the slope with respect to lag.

### 2.5 Adding trophic complexity

We also study how adding additional trophic levels impacts the relationship between *ρ*_*w*_, *ρ*_*b*_, and *ρ*(**B**), along with the impact of trophic complexity on the temporal decay of ‖**Ψ**(*j*)‖. We extend the baseline NPHD community with higher consumers in three configurations. In the first (NPHD+C), a carnivore group C consumes heterotrophs and loses biomass to detritus. In the second (NPHD+C+C2, chain), a second carnivore group C2 feeds only on C, which gives a linear food chain of increasing length. In the third (NPHD+C+C2, generalism), C2 feeds on both C and H, so the top consumer is a trophic generalist, able to consume two trophic levels. Each added group contains the same number of species as the baseline groups. The sign template of Equation 12 was extended in the same way as for the baseline food web, with positive entries in consumer rows for their prey, negative entries in prey rows for their consumers, and positive entries from every consumer group to D. Matrices for each configuration were sampled and rescaled with Equations 22 to 24. We varied *ρ*_*w*_ over a grid from 0 to 0.95 at *ρ*_*b*_ = 0, 0.3 and 0.5. Draws with *ρ*(**B**) ≥ 1 were rejected, and the fraction of accepted draws was recorded at each grid point. For the accepted draws we computed the ensemble mean of *ρ*(**B**) and the decay slope of log‖**Ψ**(*j*)‖ from Equation 25. Each configuration was compared against a dense random NPHD community with the same block scaling but no sign constraints.

Unless stated otherwise, each trophic group contained 10 species (*J* = 40 for the NPHD web) and shocks had variance *σ*^2^ = 1. Power spectra were computed analytically from Eq. 21, without smoothing, for 200 draws per panel with *ρ*(**B**) < 0.9, and summarized by the median and the 16th–84th percentile band. Each point in Fig. 6 averages 100 stationary draws, and the eigenvalue spectra in Fig. 5 pool 20 draws per panel. Decay slopes (Eq. 25) were fitted over lags 1 to 30. After rescaling, the diagonal (self-interaction) entries of each within-group block were set to their absolute values, so that each species’ own lag-one effect (its persistence) is non-negative and the within-block spectral radius equals *ρ*_*w*_ only approximately. The nutrient-forced simulation in Fig. 2 was set up so that the nutrient input *s*_*N*_ was 1.05 times the smallest value that kept every species’ stationary mean above zero. Trajectories were simulated for 365 time steps after a burn-in of 200 steps.

## 3 Results

We designed the simulations so that interactions within trophic levels and intertrophic exchange could be varied independently, as illustrated by the example community matrices for 40 species, ten in each of four trophic levels, in Figure 1. Raising *ρ*_*w*_ strengthens interactions among species in the same level (Fig. 1a vs. 1e), whereas raising *ρ*_*b*_ strengthens intertrophic exchange (Fig. 1a vs. 1c). We compared these trophic communities with random ones that have the same number of interactions in the same positions of the matrix and differ only in the signs of those interactions (Fig. 1). In the ensemble analyses (Figs. 5, 6) the random community is dense, with every between-group block present. In the trophic community, every producer is eaten by heterotrophs and every heterotroph feeds on producers, so each between-level block has a consistent sign (Fig. 1c, g), whereas in the random community the same links can be either positive or negative (Fig. 1d, h). Comparing the two separates the effect of food web structure from the effect of interaction strength. In a sample simulation with moderate interactions within levels and moderate intertrophic exchange (*ρ*_*w*_ = *ρ*_*b*_ = 0.5), individual species fluctuate around their own long-term means, while the summed biomass of each level is comparatively steady, with longer timescale oscillations (Figs. 2, 3c–d).

**Fig. 1.**
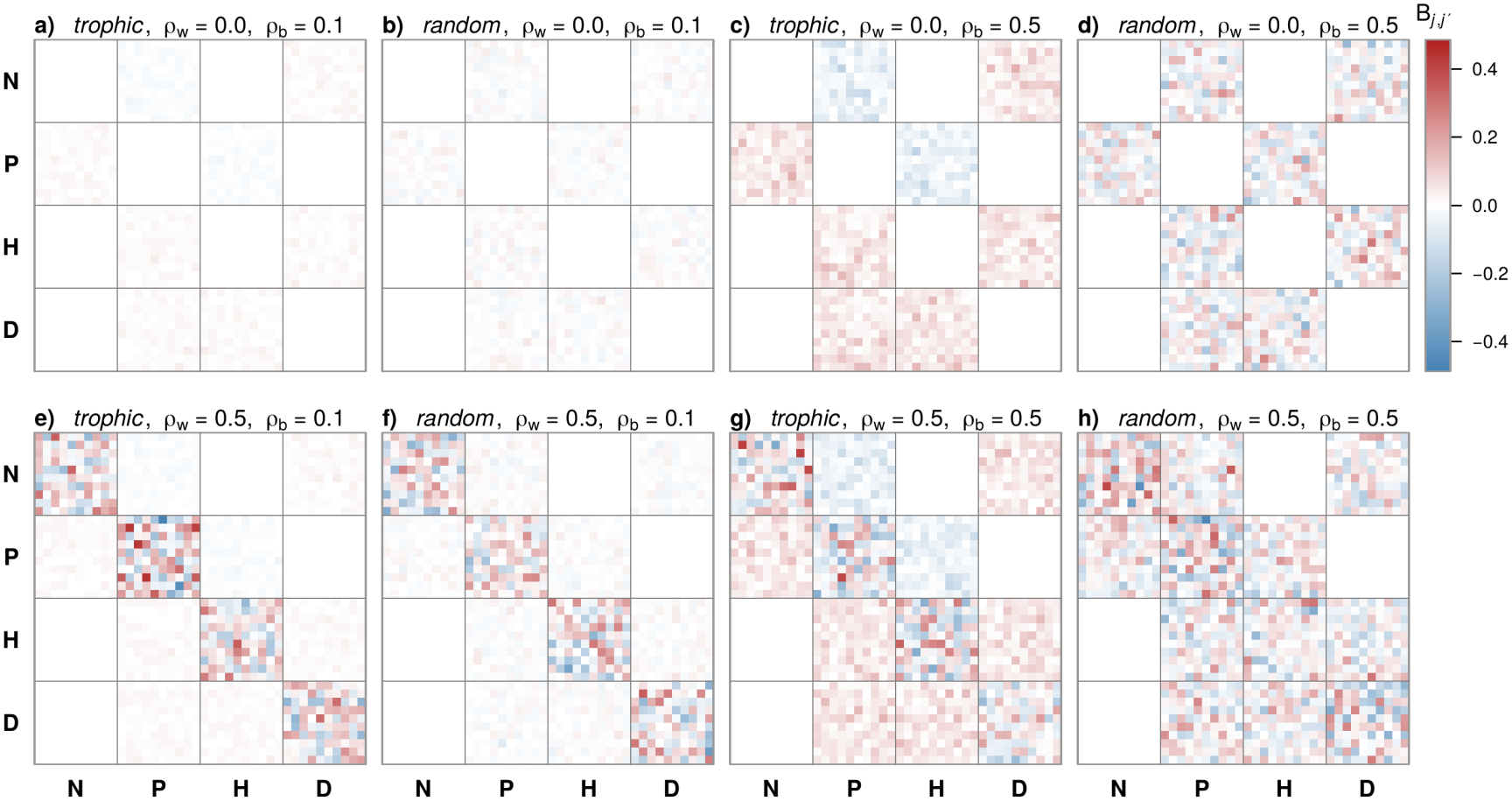
Visualization of trophically structured and unstructured community matrices. Each panel gives a heat map of matrix element magnitudes across different combinations of *ρ*_*w*_ and *ρ*_*b*_. The example community contains ten species in each of the four trophic levels, constituting 40 × 40 matrices. The same blocks are zeroed out for both trophically structured and unstructured matrices to give the same number of non-zero elements.

**Fig. 2.**
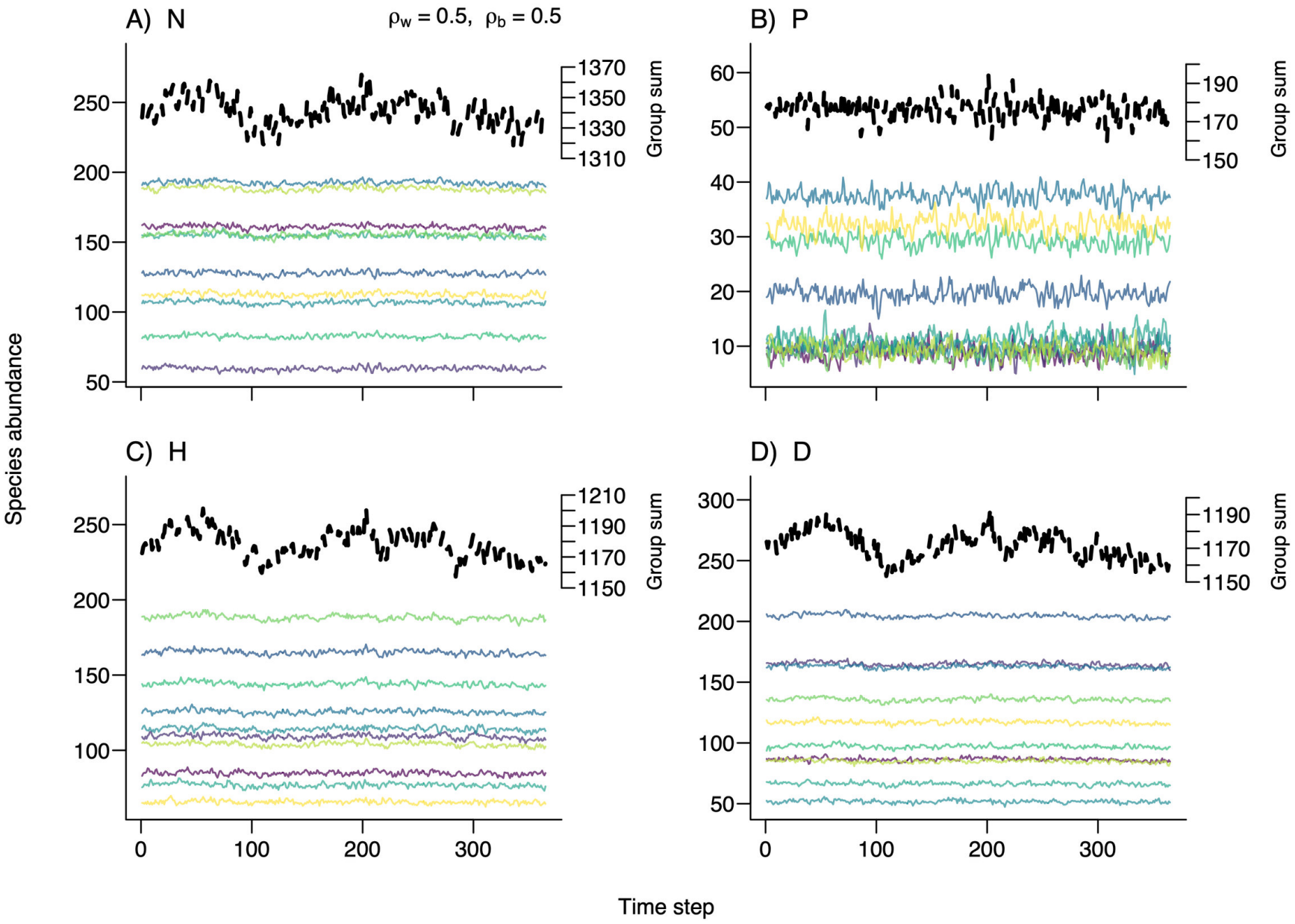
Sample realization of the trophically structured community dynamics with *ρ*_*w*_ = *ρ*_*b*_ = 0.5. Each trophic level is given as a separate panel. Within a panel, individual species are shown in color while the sum of all species in the trophic level is given in dashed black lines. Note the separate axis on the right of each panel for the trophic level sum.

**Fig. 3.**
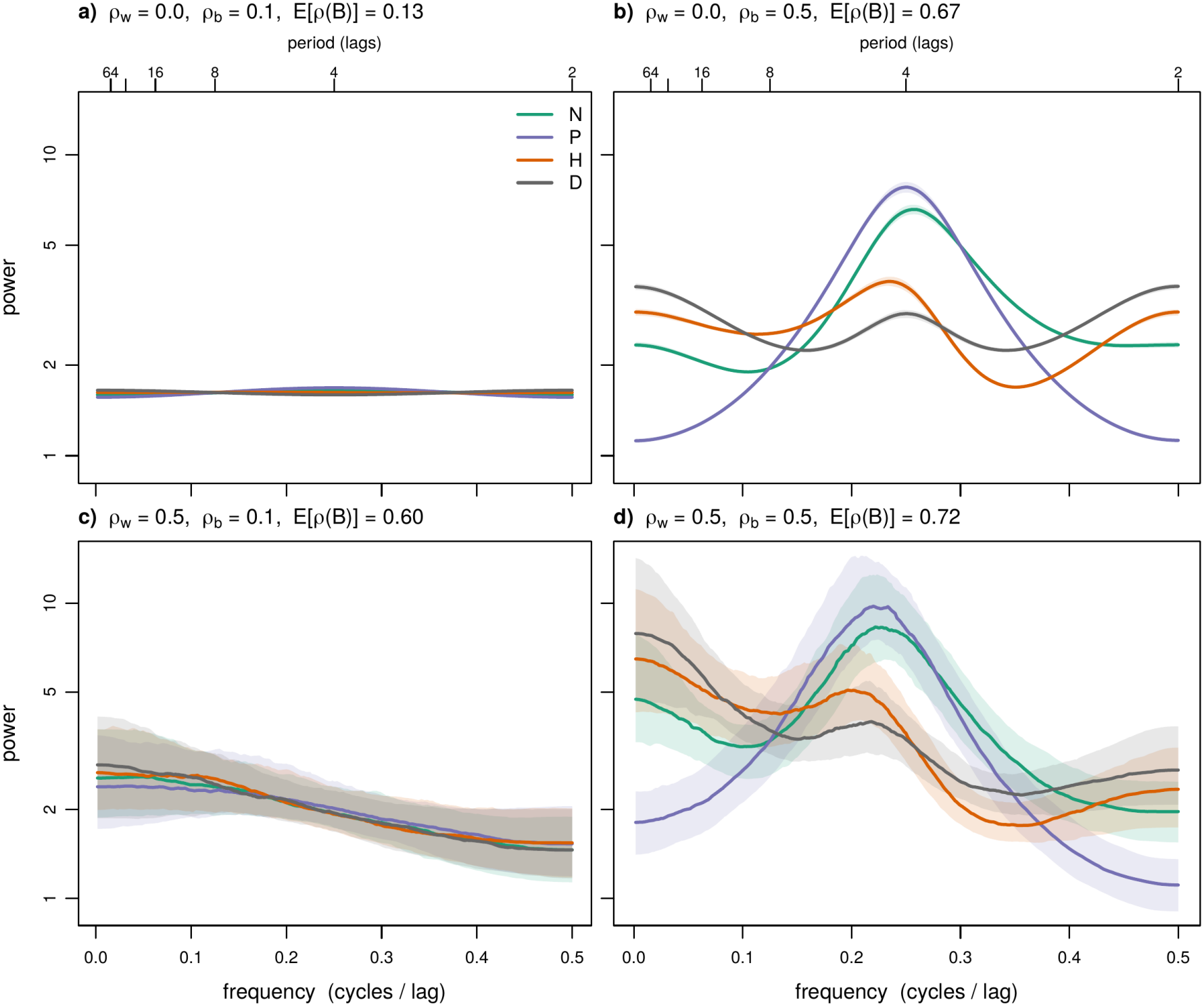
Power spectra for different combinations of *ρ*_*w*_ and *ρ*_*b*_. Panels a) and b) have no intratrophic interactions (*ρ*_*w*_ = 0) with weak (*ρ*_*b*_ = 0.1) and strong (*ρ*_*b*_ = 0.5) intertrophic exchange. Panels c) and d) have strong intratrophic interactions (*ρ*_*w*_ = 0.5) with the same two levels of intertrophic exchange. Peaks near a period of four time steps (frequency ≈ 0.25 cycles per lag) reflect damped cycling of mass around the trophic loop, while elevated power at low frequencies reflects slow, persistent fluctuations arising from intratrophic memory. Lines give the median and shading the 16th–84th percentiles across 200 draws of **B** per panel with *ρ*(**B**) < 0.9.

Interactions within trophic levels and intertrophic exchange each leave a distinct signature in how the aggregate ecosystem varies over time (Fig. 3). When both are weak, each group fluctuates like white noise, with no preferred timescale (Fig. 3a). Strong intertrophic exchange on its own produces regular cycling of mass around the nutrient–producer–heterotroph–detritus loop, which appears as a spectral peak at a period of about four time steps (Fig. 3b). The peak is strongest in producers and nutrients, because producers take part in both consumer–resource feedbacks that drive the cycle. Strong interactions within levels on their own produce a different pattern, shifting power toward low frequencies as the group totals wander slowly and disturbances take a long time to fade (Fig. 3c). This reddening of the spectrum is the aggregate signature of intratrophic memory. When both kinds of interaction are strong, the ecosystem shows slow wandering and cycling together (Fig. 3d).

The eigenvalues of the community matrix explain these patterns and show how food web structure modifies them (Figs. 4, 5). When all interactions are weak, the eigenvalues sit close to zero and every disturbance fades quickly (Fig. 5, first row). With strong intertrophic exchange, mass cycles among levels, and this appears in the spectrum as a pair of eigenvalues standing apart from the rest on the imaginary axis, near ±0.65*i* for the baseline NPHD web (Fig. 5, second row). Eigenvalues in this position mean that a disturbance returns as a damped trophic cycle rather than simply fading, and they are the source of the spectral peak in Fig. 3b. Cycles last longer the farther these eigenvalues lie from zero, and they lie farther out in more complex webs, at about ±0.8*i* for the longest chain (NPHD+C+C2) and ±0.9*i* when the top consumer feeds on two levels. The random community has no such cycling eigenvalues, and its eigenvalues simply fill a disk, as expected when interactions have no structure. Strong interactions within levels have a different effect, spreading many eigenvalues into a broad cloud that nears the stability boundary (Fig. 5, third row). Each of these eigenvalues is a slow mode of change in species composition, and together they produce the slow wandering of group totals seen in Fig. 3c.

**Fig. 4.**
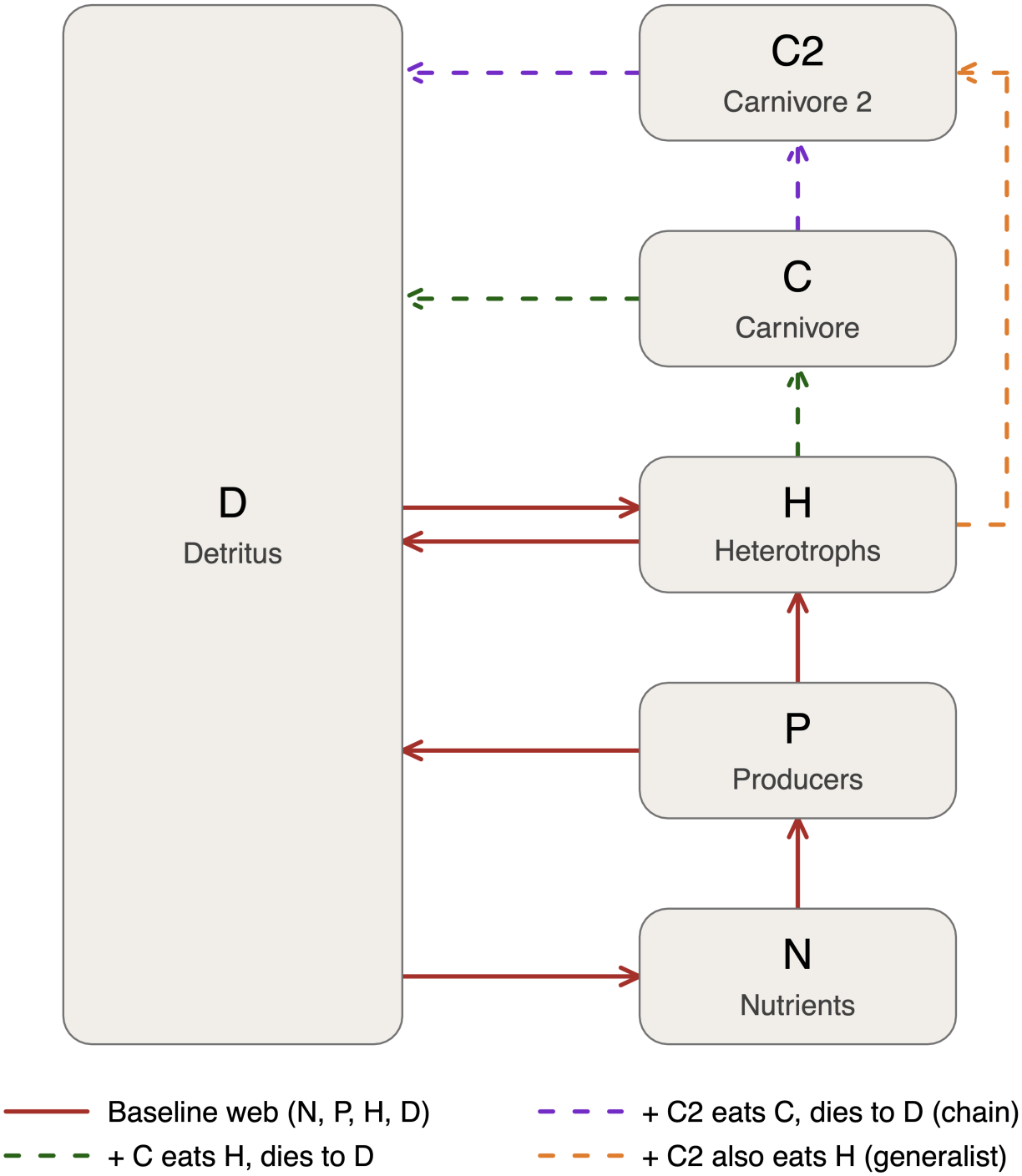
Trophic network configurations. Red arrows connect the main trophic components of N, P, H, and D. Three additional configurations are shown: i) one additional higher consumer (C) that consumes H (green dashed arrows); ii) two additional higher consumers (C and C2) where the top consumer only consumes C, forming a linear chain (purple dashed arrows); and iii) the same two consumers where C2 feeds on both C and H, making it a trophic generalist (orange dashed arrows). All consumers lose biomass to D.

**Fig. 5.**
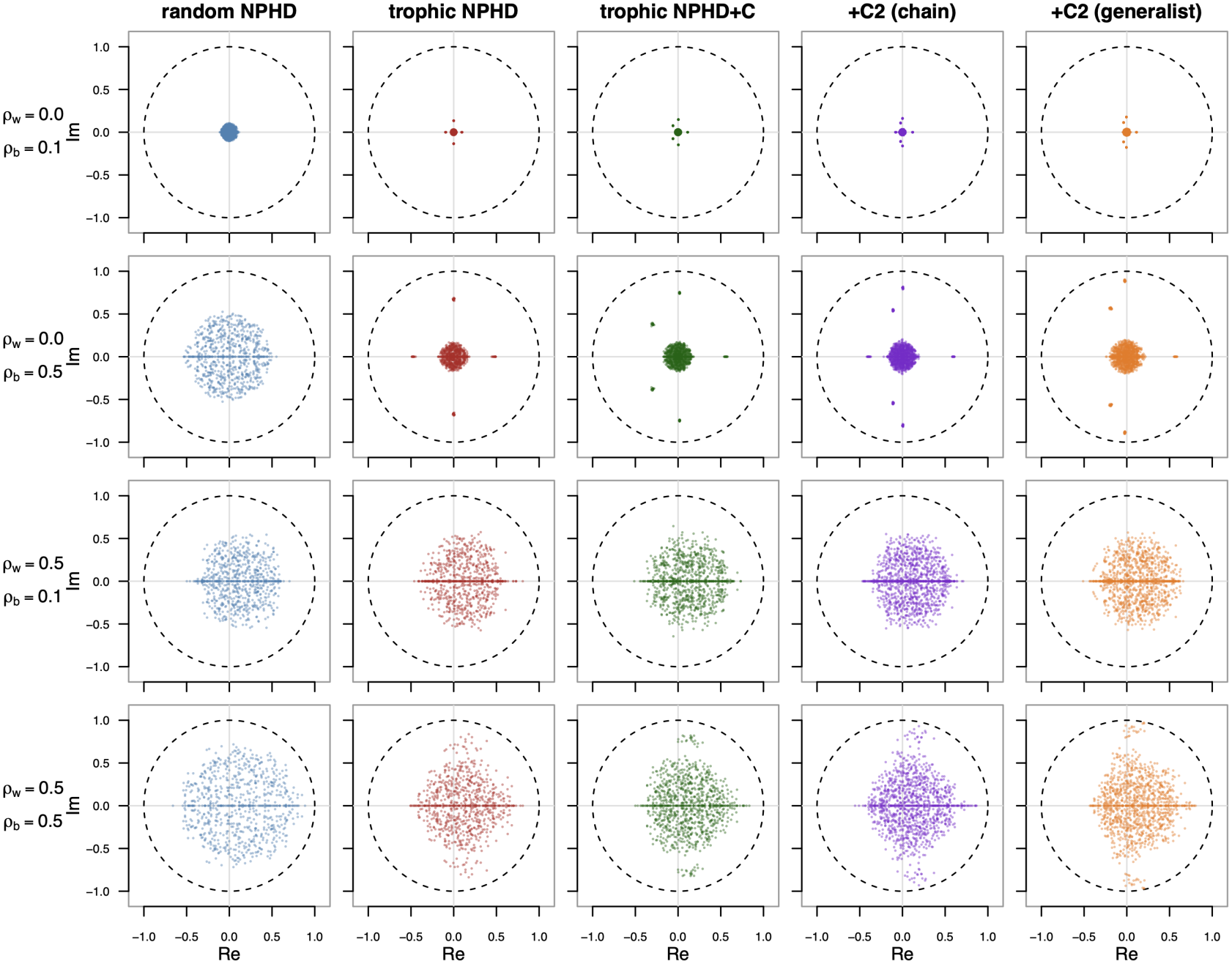
Eigenvalue spectra of the community matrix **B** in the complex plane for the five food web topologies in Fig. 4. Columns give the random NPHD community and the trophic NPHD, NPHD+C, NPHD+C+C2 chain and NPHD+C+C2 generalist configurations of Fig. 4. Rows give combinations of *ρ*_*w*_ and *ρ*_*b*_. Points pool eigenvalues across ensemble draws, and the dashed circle marks |*λ*| = 1, the boundary of stationarity.

**Fig. 6.**
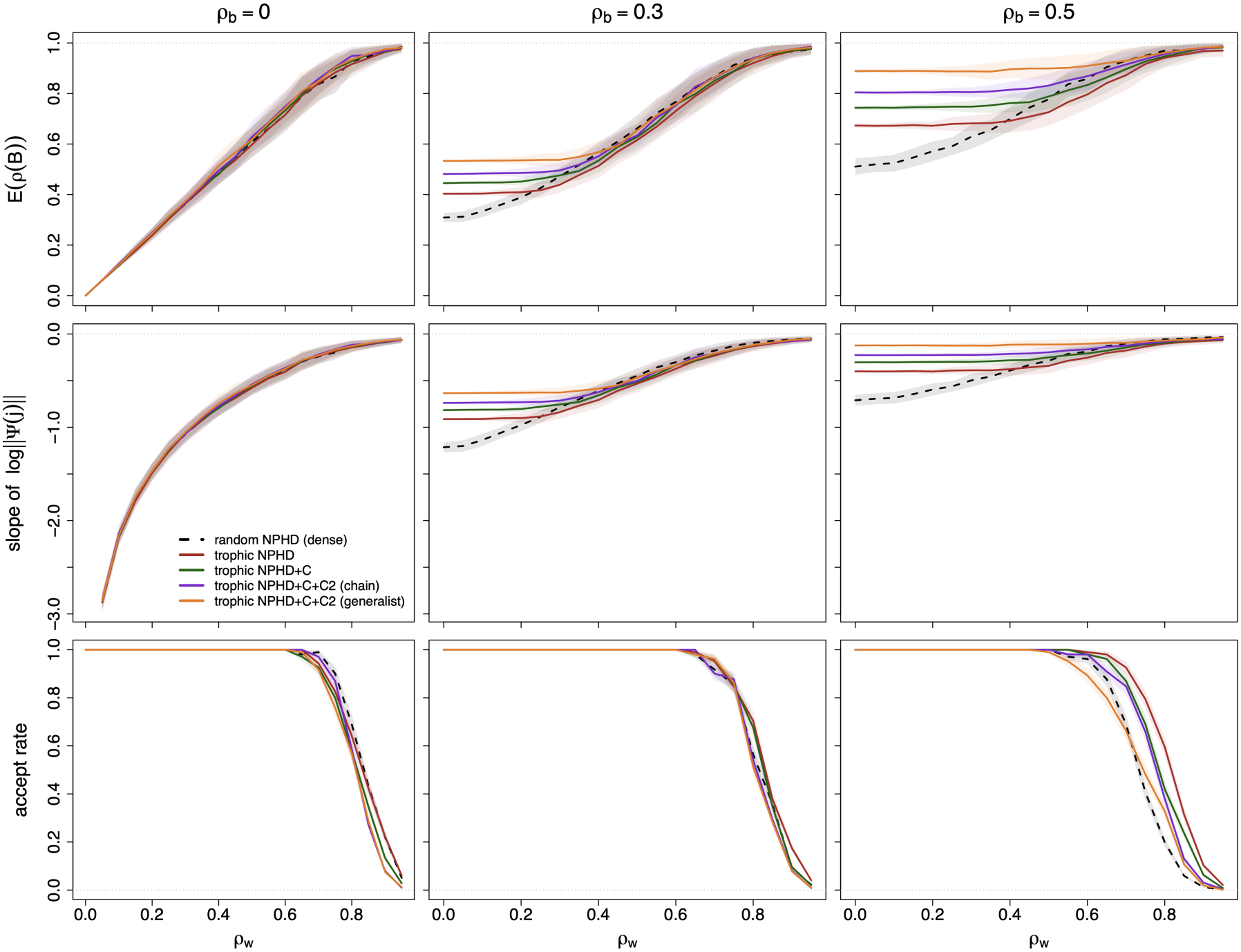
Dynamical properties of the community matrix ensemble as a function of intratrophic memory *ρ*_*w*_ for the food web configurations in Fig. 4, compared with a dense random NPHD community (dashed black). Columns give *ρ*_*b*_ = 0, 0.3 and 0.5. Top row, ensemble mean spectral radius E[*ρ*(**B**)]. Middle row, slope of log‖**Ψ**(*j*)‖ with lag (Equation 25), where values closer to zero indicate slower decay of perturbations. Bottom row, fraction of sampled matrices accepted as stationary (*ρ*(**B**) < 1). Where few draws are accepted (high *ρ*_*w*_), the statistics describe only the stationary subset. Lines give ensemble means and shading ±1 SD across accepted draws (±1 binomial SE for the acceptance rate).

Food web structure and food chain length determine the interplay between intertrophic and intratrophic dynamics (Fig. 6). Without intertrophic exchange (*ρ*_*b*_ = 0), memory depends only on interactions within levels, and all food webs behave similarly (Fig. 6, top and middle left). As levels are coupled, food web structure generates memory (Fig. 6, top center and right). At *ρ*_*b*_ = 0.5 and *ρ*_*w*_ = 0, each added trophic level lengthens this memory, with the spectral radius rising from about 0.67 in the baseline NPHD web to 0.74 with one carnivore and 0.80 for the longest chain, and reaching 0.9 when the top consumer feeds on two levels. Perturbations decay correspondingly more slowly, with the decay slope going from about −0.4 in the baseline web to −0.12 in the generalist web (Fig. 6, middle right). Consumer generalism therefore adds more memory than lengthening the chain by one more level. The random community, which has the same interaction strengths but mixed signs, shows little memory at low *ρ*_*w*_ and has a decay slope near −0.7, indicating that the consistent feeding relationships of a food web, and not interaction strength alone, are what create this memory. As interactions within levels strengthen beyond *ρ*_*w*_ ≈ 0.6, memory rises toward its maximum in every web and intratrophic dynamics override the differences among food web structures. This added memory comes at the cost of stability, since the fraction of stable communities drops sharply over the same range of *ρ*_*w*_, beginning earliest in the generalist web at *ρ*_*w*_ ≈ 0.5 (Fig. 6, bottom row). These patterns are robust to unequal numbers of species across trophic levels (Appendix, Figs. S1–S4). In bottom-heavy communities, where producers are the most diverse group and top consumers the least, and in top-heavy communities with the reverse arrangement, the power spectra and eigenvalue spectra show the same four regimes as in the equal-sized case, with similar spectral radii.

## 4 Discussion

Ecosystem models often represent individual trophic levels as one or a few bulk pools, ignoring intratrophic interactions among species. Using idealized linear systems, we showed that intratrophic interactions give the aggregate ecosystem memory of its past states (Ogle et al. 2015; Johnstone et al. 2016), shifting variability toward long timescales and slowing recovery from disturbance. Additional trophic structure, longer food chains, and generalist top consumers further lengthen memory. Below we frame our results using concepts of aggregate and compositional variability, discuss implications for nonlinear models and how intratrophic memory might be represented in bulk models, and finish by calling for closer collaboration between community ecologists and ecosystem modelers to improve the accuracy and realism of ecosystem models.

Separating dynamics at the species and aggregate levels connects to ideas distinguishing aggregate and compositional variability (Micheli et al. 1999) where compositional variability describes changes in the relative abundances of species and aggregate variability describes changes in bulk properties like total biomass. Our framework gives this distinction a dynamical basis. Because each aggregate group is the sum of its species (Equation 15), its variance equals the sum of the species variances plus the covariances among species within the group (Equation 17). When species within a level compensate for one another, covariances are negative and the aggregate is more stable than its members, as in Fig. 2 (Gonzalez and Loreau 2009; Loreau and de Mazancourt 2013). Aggregate variability is therefore set by how intratrophic and intertrophic interactions shape the covariance structure among individual and groups of species. Importantly, lower aggregate variance does not imply shorter memory, as the same aggregate can be less variable than its members and at the same time more persistent, with a reddened spectrum (Fig. 3c).

While our analysis is linear, we suggest the main insights can extend to nonlinear ecosystem models. First, the community matrix of our model can be read as the Jacobian of a nonlinear model near a stable equilibrium (Ives et al. 2003), so the linear analysis describes how such a model responds to small disturbances around that state. Second, several findings are expected to hold qualitatively beyond the equilibrium regime. A general result from statistical physics is that aggregating any system of interacting variables leaves the aggregate with memory and colored noise inherited from the variables that were averaged out (Mori 1965; Zwanzig 1961). In the Mori–Zwanzig framework, removing unresolved variables from a linear or nonlinear dynamical system yields an equation for the retained variables that includes a memory term depending on their past states and a noise term generated by the variables that were removed. Ecosystem memory arising from intratrophic dynamics is therefore not an artifact of linearity. For a nonlinear ecosystem model, these terms can be estimated by fitting lagged autoregressive terms to the aggregated output of a species-resolved simulation (Chorin and Lu 2015). The qualitative picture developed here should hold broadly, although the quantitative details will depend on the particular model.

The aggregate memory predicted here can also be tested with observations. If intratrophic dynamics leave memory in the aggregate, time series of bulk quantities such as total phytoplankton biomass or chlorophyll should show autocorrelation beyond lag one, and a VARMA model should fit better than a first-order VAR (Ives et al. 2003; Lütkepohl 2005). Where species-resolved and aggregate time series are available together, as in long-term plankton monitoring programs, the community matrix can be estimated directly and its predicted aggregate spectrum compared. Such tests would show whether intratrophic memory in real communities is large enough to matter for the predictions of bulk ecosystem models.

The computational cost of splitting bulk trophic pools into many species is perhaps the main obstacle to resolving intratrophic dynamics in large-scale ecosystem models. In a three-dimensional marine ecosystem model, for example, each added species is an additional tracer that must be transported, mixed and integrated in every grid cell at every time step, so cost grows roughly in proportion to the number of species. The complexity of interactions grows faster, as a full interaction or grazing matrix among *J* species has up to *J*^2^ entries. Models that resolve tens to hundreds of plankton species are therefore substantially more expensive than bulk models with a handful of state variables (Follows and Dutkiewicz 2011).

Unfortunately, tuning the parameters of a bulk model can only partly account for intratrophic timescales. Whether the model is linear or nonlinear, the dynamics of a bulk model near equilibrium has as many intrinsic timescales as it has groups, set by the eigenvalues of its Jacobian. Lowering loss rates such as mortality, respiration or remineralization, or weakening grazing feedback, reduces the turnover rate and lengthens the timescale, letting the group recover more slowly after a disturbance. In the full community, however, the recovery of a group combines several fast and slow timescales arising from both intratrophic and intertrophic processes, so that its autocorrelation is a weighted sum of decaying terms. A tuned bulk model produces only as many such terms as it has groups and cannot reproduce the full mixture of fast and slow modes. A tuned model can therefore match either the short-term behavior or the long-term variability, but not both. Tuning may also assume the incorrect mechanism. In the community, memory comes from shifts in composition that take time to reverse, whereas the tuned model may assign memory to a slow physiological rate parameter (Anderson 2005; Ward et al. 2010).

Because tuning alone cannot capture intratrophic memory, an alternative is to give bulk models additional structure that implicitly accounts for memory. Consider a minimal model with one nutrient pool *N* and one aggregate producer group *P*,

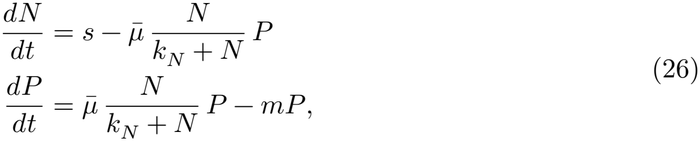

where *s* is the external nutrient supply, *m* is the producer loss rate, *k*_*N*_ is the half-saturation constant for nutrient uptake, and 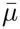 is the growth rate averaged over intratrophic species. In a standard bulk model 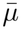 is a fixed parameter. Instead, it can be allowed to relax slowly toward the value favored by current conditions,

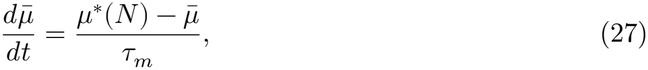

where *μ*^*^(*N*) is the mean growth rate that competitive community assembly would select at the current environmental conditions. The same could be done for other system parameters. The timescale *τ*_*m*_ plays the role of the intratrophic timescale, with 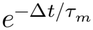 analogous to *ρ*_*w*_ in our linear analysis. When *τ*_*m*_ is long, this adds a slow eigenvalue close to −1/*τ*_*m*_ to the fast NP dynamics, so a perturbation to the nutrient supply decays quickly at first and then slowly as the community-mean growth rate readjusts. The approach is similar to trait-based models that track the mean of a trait distribution. Wirtz and Eckhardt (1996) introduced effective variables, in which a functional group carries a community-mean trait that adapts to changing conditions, and Norberg et al. (2001) showed that the mean trait changes at a rate proportional to the trait variance, analogous to the selection term of the Price equation (Price 1970). Later work extended this to continuous trait distributions at a fraction of the cost of multi-species models (Bruggeman and Kooijman 2007; Merico et al. 2009), while self-assembling models such as Darwin resolve many taxa explicitly (Follows et al. 2007; Dutkiewicz et al. 2020) and could supply the fine-grained dynamics that an aggregate memory term should reproduce.

We further suggest that the neglect of intratrophic dynamics in ecosystem models partly reflects the diverging traditions of biogeochemistry and community ecology, and limited interdisciplinary communication between them (Hagen 1992; Golley 1993). Ecosystem models used to predict carbon and nutrient cycling are largely developed within biogeochemistry and the earth sciences, with organismal and community detail often left implicit (Le Quéré et al. 2005; Follows and Dutkiewicz 2011; Treseder et al. 2012; Lennon et al. 2024). Biogeochemical ecosystem models descend from compartmental ecosystem models (Lindeman 1942; Odum 1953; Fasham et al. 1990) and are often built to couple with earth system models, so they are judged mainly on mass conservation, numerical stability and agreement with global biogeochemical observations (Anderson 2005). Community ecologists, by contrast, treat the number, identity and interactions of species as the objects to explain (Hutchinson 1959), and have shown that richness and composition affect productivity, nutrient cycling, and stability (Loreau et al. 2001). Yet neither perspective describes an ecosystem on its own, as biogeochemistry is carried out by organisms whose abundances are shaped by interactions within and between trophic levels (Prowe et al. 2012; Schmitz et al. 2014; Vallina et al. 2014). In a more holistic view, an ecosystem couples community and biogeochemical processes, with aggregate behavior emerging from the interplay of intertrophic and intratrophic dynamics (Loreau et al. 2003; Loreau 2010; Massol et al. 2011).

In conclusion, aggregating species into bulk trophic pools is often a necessary simplification but has important dynamical implications. We showed that interactions within trophic levels give the aggregate ecosystem a non-Markovian memory and redden the spectrum of ecosystem variability, ultimately slowing recovery from perturbation. Ecosystem models that ignore intratrophic dynamics are therefore likely to misjudge how quickly ecosystems respond. Closing this gap is a computational and conceptual challenge that will require community ecologists and ecosystem scientists to find common purpose in improving the understanding of ecosystem dynamics and the ability to predict responses to environmental change.

## Appendix

**Fig. S1.**
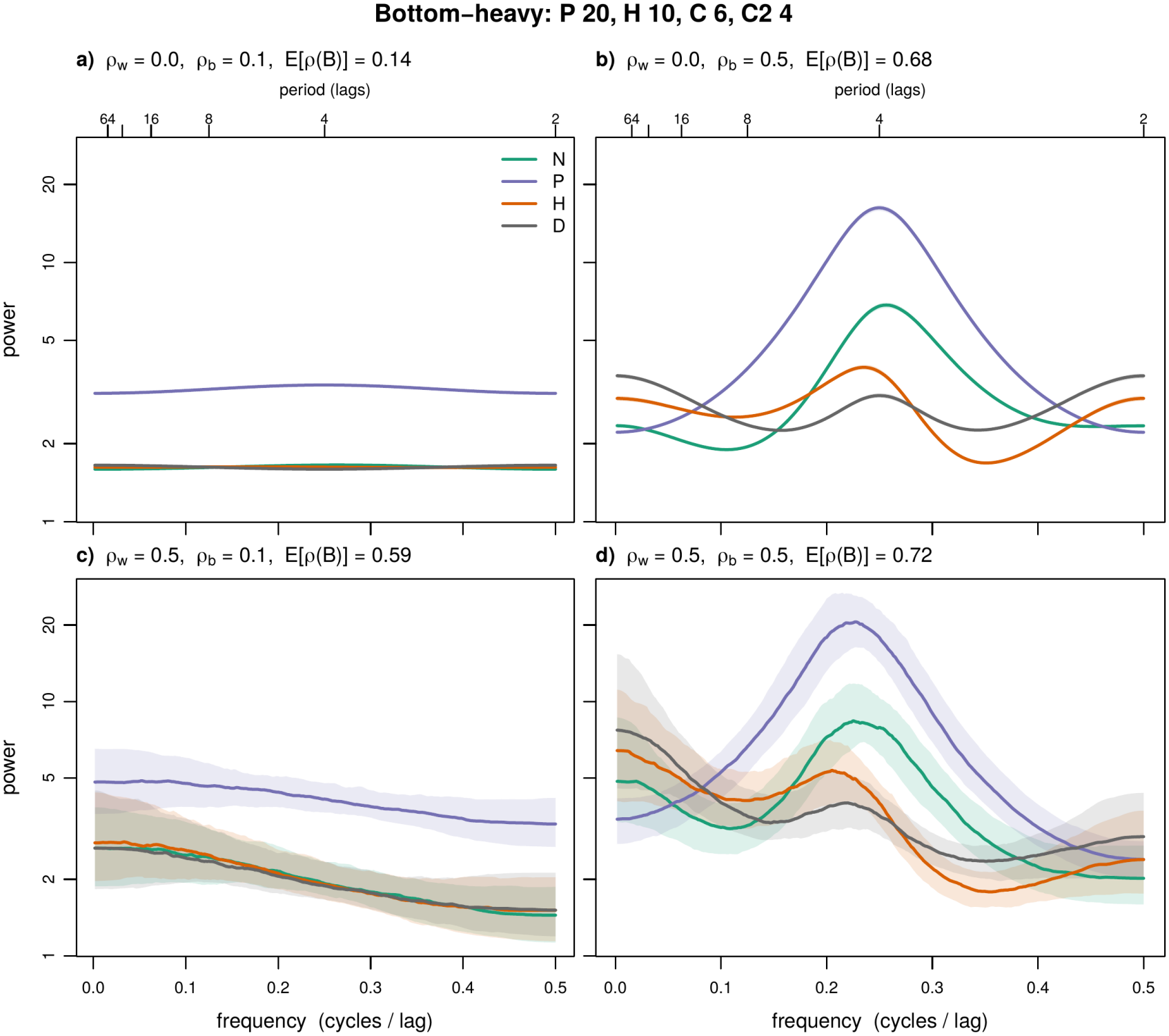
Power spectra of the N, P, H and D group totals for the bottom-heavy web (P 20, H 10, C 6, C2 4; N and D 10), at *ρ*_*w*_ = 0 and 0.5 (rows) and *ρ*_*b*_ = 0.1 and 0.5 (columns). Lines give the median over 200 draws with *ρ*(**B**) < 0.9 and shading the 16th–84th percentiles. Compare Fig. 3.

**Fig. S2.**
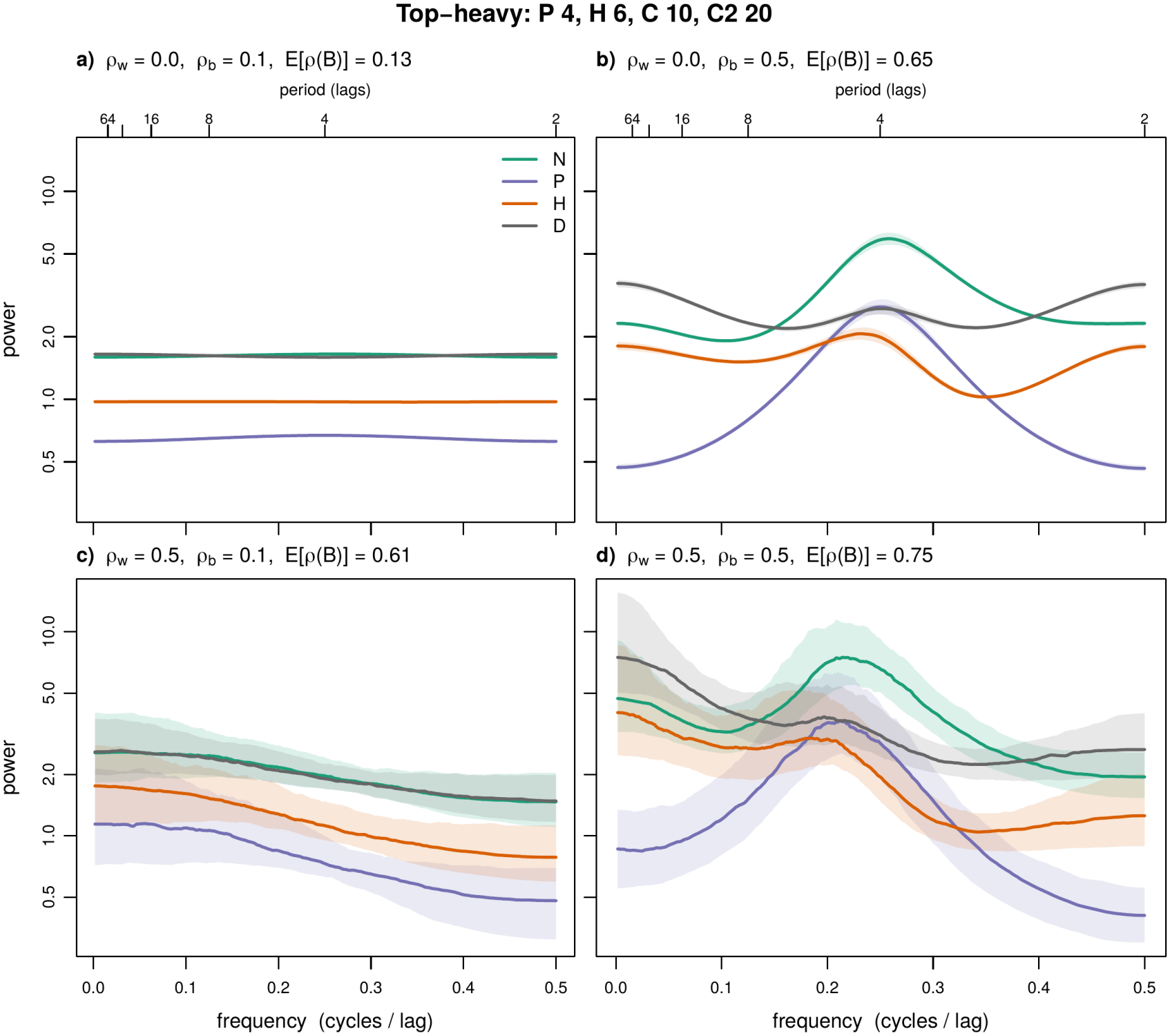
As Fig. S1 for the top-heavy web (P 4, H 6, C 10, C2 20; N and D 10).

**Fig. S3.**
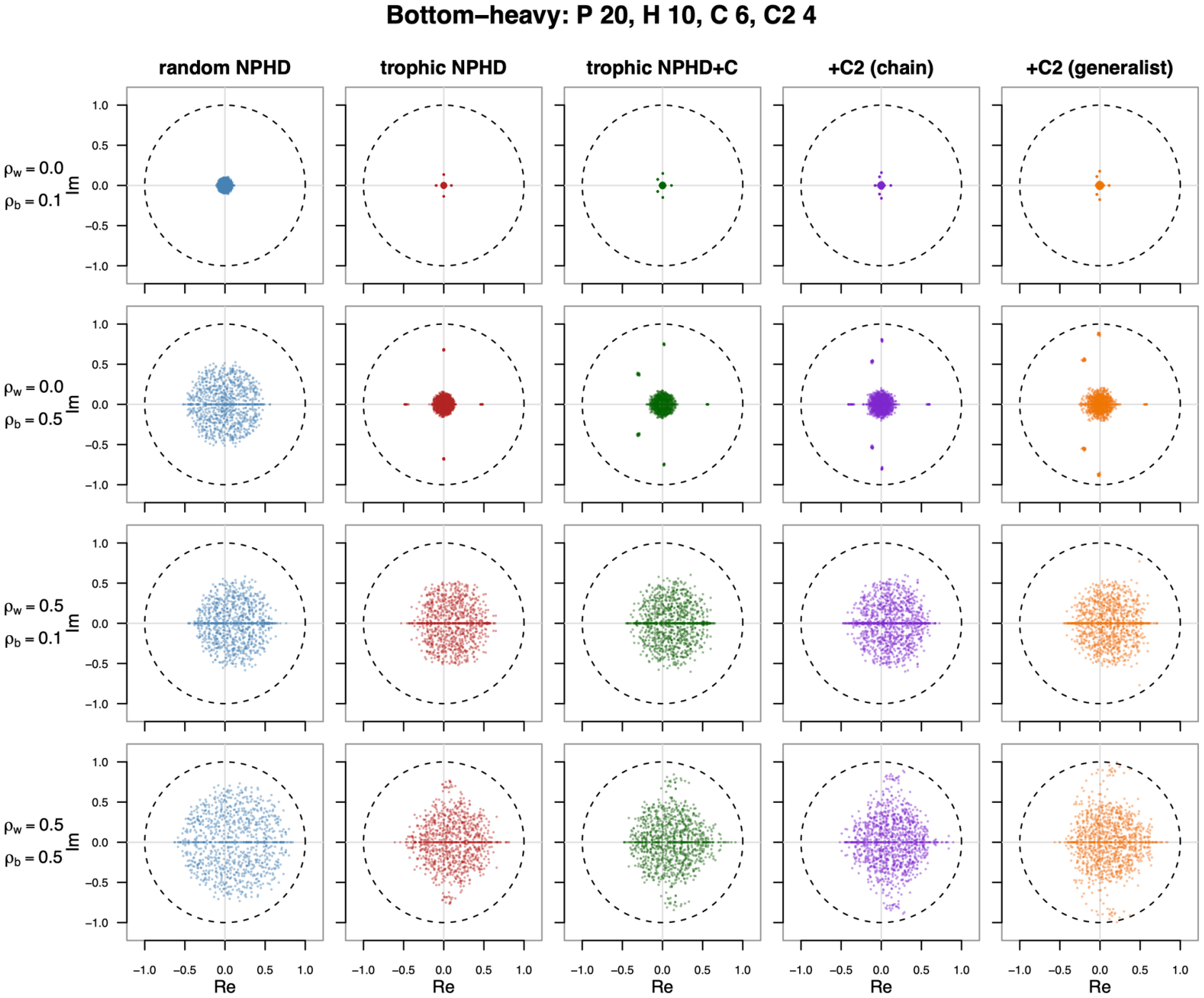
Eigenvalues of **B** pooled over 20 draws for the five food web configurations (columns) and four combinations of *ρ*_*w*_ and *ρ*_*b*_ (rows), for the bottom-heavy web. Dashed circle, |*λ*| = 1. Compare Fig. 5.

**Fig. S4.**
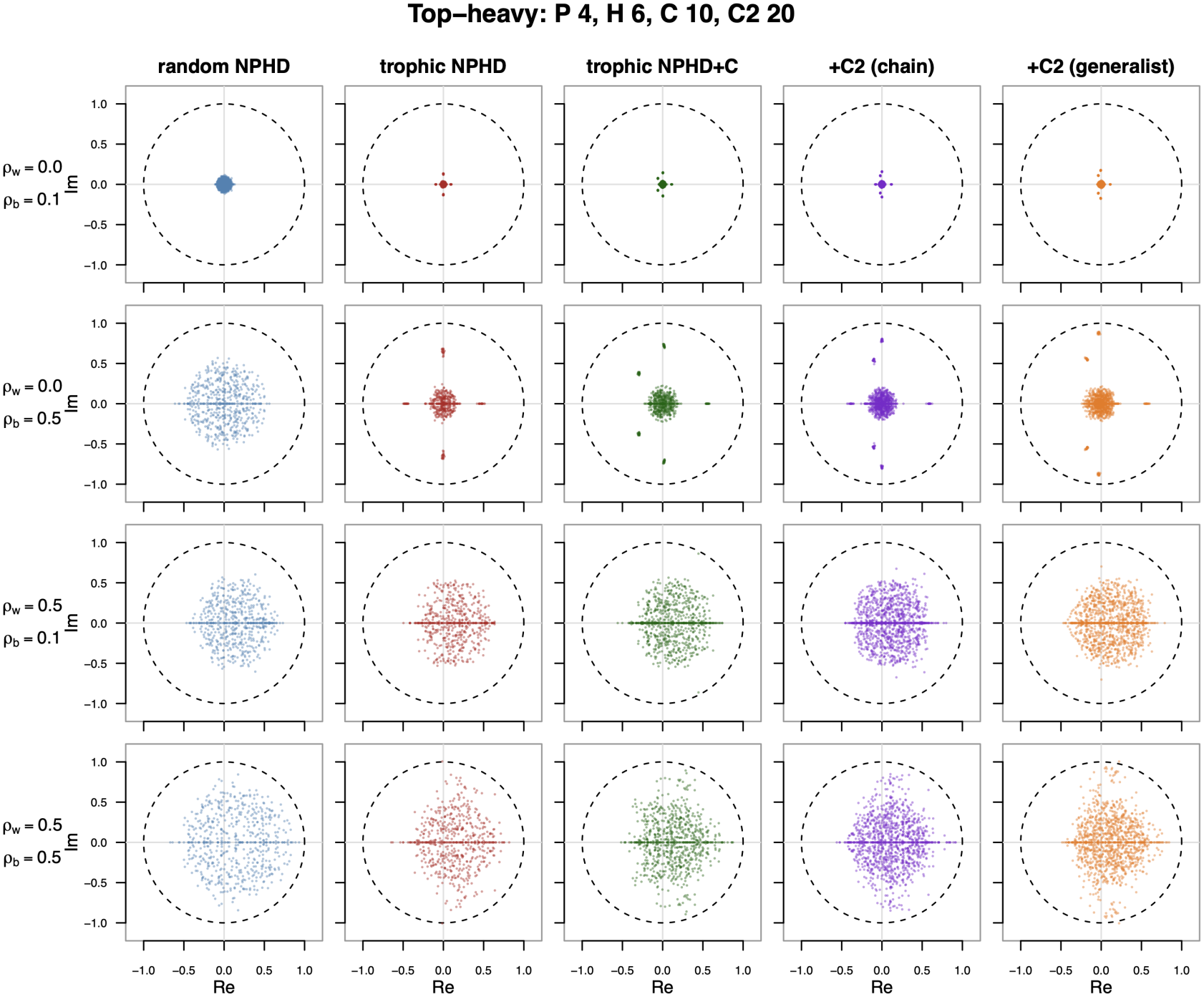
As Fig. S3 for the top-heavy web.

### Sensitivity experiments

To test whether the results depend on equal group sizes, we repeated the power-spectrum and eigenvalue analyses with unequal numbers of species per trophic level, keeping all other settings and random seeds as in the main text. In the bottom-heavy web, P has 20 species, H 10, C 6 and C2 4. In the top-heavy web, P has 4, H 6, C 10 and C2 20. The nutrient and detritus pools have 10 species in both. Figs. S1 and S2 give the power spectra and Figs. S3 and S4 the eigenvalue spectra.

## Data and Code Availability

This study uses no empirical data. All code needed to reproduce the simulations and figures is in the repository https://github.com/gregbritten/VAR_ecosystem_memory_public, which will be archived with a DOI at publication.

## AI Use Statement

Claude (Anthropic) was used to help write the random matrix simulations in R and test the code for edge cases. Claude was also used for proof-reading the text and confirming the correctness of the mathematical equations. The author reviewed, edited, and verified all AI-assisted code, mathematics, and text. The author takes full responsibility for the content.

## Author Contributions

G.L.B. conceived the study, developed the theoretical and mathematical approach, wrote the simulation code with AI assistance, and wrote the manuscript with AI proofreading.

